# Acute effects of a flavored nicotine-salt e-liquid on *Daphnia magna*: immobility, impairment and delayed mortality in an exploratory test

**DOI:** 10.64898/2026.12.21.775706

**Authors:** Felix Biefel, Leonie Michel, Klaus Hoppenheidt

## Abstract

Discarded e-cigarettes contain e-liquid residues whose effects on aquatic organisms are largely unknown. We ran an exploratory acute *Daphnia magna* test, based on OECD Test Guideline 202, with a blueberry-flavored nicotine-salt e-liquid (declared 10 mg mL^−1^ nicotine) at six nominal concentrations (20–1,000 µL L^−1^, equivalent to 0.2–10 mg L^−1^ nicotine) in M4 medium. Besides mortality and immobility, we scored impairment (sticky attachments, slowed swimming); NaCl served as a sensitivity check. Mortality up to 72 h was low and unrelated to concentration, so no LC_50_ could be determined. The 48-h EC_50_ for immobility was 160 µL L^−1^ (1.6 mg L^−1^ nicotine equivalent), below the 48-h EC_50_ of nicotine in the ECHA registration dossier (3 mg L^−1^), and impairment occurred at still lower concentrations. At high concentrations, animals stayed immobile but alive for 72 h, whereas impairment at 94 µL L^−1^ was largely reversible. In a spot check after 6 d, however, almost all counted animals at ≥ 94 µL L^−1^ were dead, whereas all animals at ≤ 43 µL L^−1^ were alive, over half of those at 43 µL L^−1^ apparently hyperactive (not quantified). Starvation and delayed nicotine action are possible causes; a recovery attempt failed. Because this was a single exploratory test, whose limitations are discussed in the text, further research is needed to identify which constituents and mechanisms cause these effects.

## 1 Introduction

Electronic cigarettes (e-cigarettes) heat a liquid, the e-liquid, which usually consists of propylene glycol and glycerol with flavorings and, in most products, nicotine. Discarded devices and refill containers can still contain e-liquid, which may be released during disposal, collection and treatment or when the devices are littered, and can then reach the environment. In Germany, nicotine-containing refill containers may hold at most 10 mL, nicotine-containing disposable e-cigarettes at most 2 mL, and the nicotine content may not exceed 20 mg mL^−1^ (§ 14 TabakerzG). All sellers of e-cigarettes have been obliged to take back used devices since 1 July 2026 (Stiftung Elektro-Altgeräte Register, 2026), and a ban on the sale of disposable e-cigarettes is being prepared (Deutsches Ärzteblatt, 2026). These measures address the device, its battery and its raw materials. The environmental effects of the liquid residue are a separate question.

For wastes, biotests can be used to assess ecotoxicity (hazard property HP 14); there are no specific biotest requirements at the EU level, but the German Environment Agency published a recommendation in 2013, for which updates have been proposed (Duis et al., 2024). A biotest responds to the mixture as a whole, including constituents whose properties are unknown, and we have recently established *Daphnia* tests for this purpose in our laboratory.

Nicotine is acutely toxic to *Daphnia magna*. In the registration dossier at the European Chemicals Agency, the 48-h EC_50_ for immobilization was 3 mg L^−1^ (95% CI 1.68–5.36), with a no-observed-effect concentration (NOEC) of 2.1 mg L^−1^ and a lowest-observed-effect concentration (LOEC) of 4.5 mg L^−1^, tested at 0.43–10 mg L^−1^ with measured concentrations of 98–103% of nominal (ECHA, 2018). The dossier study was a GLP-compliant, semi-static test according to OECD Test Guideline 202 (key study, reliability 1), with medium renewal after 24 h. In chronic exposure, nicotine reduced the number of juveniles at 100 µg L^−1^ and induced male offspring at ≥ 10 µg L^−1^ (Oropesa et al., 2017). For complete e-liquids, we are not aware of published experimental ecotoxicity tests; a recent computational screening of an e-liquid mixture stated that no published study had evaluated the ecotoxicological characteristics of e-liquids (Massarsky et al., 2025). The flavorings are numerous and mostly undisclosed, and their effects on aquatic organisms, alone or in combination with nicotine, are largely unknown.

In the standard acute test, immobilization is recorded after 24 and 48 h, and the EC_50_ is calculated for 48 h (OECD, 2004). Other effects on the animals are not part of the EC_50_, although the guideline asks to report any abnormal behavior or appearance (OECD, 2004). For adhering or coating materials, physical effects have been described that mortality may miss. Flowback and produced water from hydraulic fracturing physically impaired *D. magna* and rendered the animals immobile at the water surface, at concentrations significantly lower than the median lethal concentration (Blewett et al., 2018). Titanium dioxide nanoparticles coated the organisms’ surface and disrupted molting, and toxicity was shown with exposure times of 72–96 h, longer than in standard short-term tests (Dabrunz et al., 2011). Swimming behavior of daphnids has been proposed as a more sensitive biomarker than mortality and immobilization for subtle effects at low concentrations (Bownik, 2017) and responded at lower concentrations than immobilization and reproduction for neonicotinoids and fipronil (Saalmann et al., 2025).

Here we report an exploratory acute *D. magna* test with a flavored nicotine-salt e-liquid. Our aims were (i) to find out whether the e-liquid causes acute effects at nominal concentrations of 20–1,000 µL e-liquid per liter (0.2–10 mg L^−1^ nicotine equivalent), (ii) to test whether an additional impairment endpoint (sticky attachments, slowed swimming) adds information to mortality and immobility, and (iii) to document how such a test can be run in an applied, non-accredited laboratory, with a sensitivity check using NaCl. Light microscopy, video recordings of swimming, and the extension of the observation to 6 d with feeding and a recovery attempt were not primary aims; they were carried out as spot checks on single animals or vessels to describe the effects observed and are reported as such.

## 2 Materials and methods

### 2.1 Test organisms and medium

*Daphnia magna* Straus were taken from a laboratory culture kept at 21 ± 2 °C with a 16:8 h light:dark cycle, weekly medium renewal and feeding on working days with *Desmodesmus subspicatus*. The animals descend from a clone that was specially developed in our laboratory from a single mother animal; the clone originates from the Bavarian Environment Agency (LfU), Augsburg. For both tests, neonates of the second brood were used; the offspring of the first brood were discarded. All offspring present in the culture vessels were removed beforehand, so that the test animals were not older than 24 h. Both tests reported here were run in standard Elendt M4 medium (Elendt, 1990; Elendt & Bias, 1990; OECD, 2004), a synthetic high-hardness medium with added trace elements, including selenium, and vitamins; the culture was also kept in this medium.

### 2.2 Test substance and test solutions

We tested a commercially available, blueberry-flavored nicotine-salt e-liquid for refillable e-cigarettes with a declared nicotine content of 10 mg mL^−1^, which is below the legal maximum of 20 mg mL^−1^. Brand, manufacturer and batch are not disclosed; the product is referred to as “the e-liquid”.

The complete composition of the e-liquid is not known to us, because the manufacturer does not disclose the flavor compounds. According to retailer information for the 20 mg mL^−1^ version of the same product line, the liquid contains propylene glycol (PG), glycerol (VG), natural and artificial flavorings and nicotine benzoate at a PG:VG ratio of 50:50. We assume the same composition for the 10 mg mL^−1^ version. We therefore estimate the volume fractions at about 46% PG, 46% VG, 5% flavorings (range 3–10%) and 1.5–2% nicotine benzoate (calculated from 10 mg mL^−1^ nicotine, assuming a 1:1 salt); these are estimates and not analytical results. At the highest test concentration (0.1% v/v e-liquid), each carrier would be present at about 0.05% v/v, i.e., about 0.5 g L^−1^ propylene glycol and 0.6 g L^−1^ glycerol (densities 1.04 and 1.26 g mL^−1^).

Because the test item is the product as a whole and not nicotine alone, concentrations are nominal and expressed as the volume of e-liquid per liter of test medium (µL L^−1^). The nicotine equivalent follows from the declared content: 1 mg L^−1^ nicotine corresponds to 100 µL L^−1^ e-liquid (0.01% v/v), and it is given in parentheses where the results are compared with data for nicotine. The series was 0 (control), 20, 43, 94, 210, 450 and 1,000 µL L^−1^ (spacing factor ≈ 2.2), equivalent to 0.2–10 mg L^−1^ nicotine. It follows the nicotine concentrations tested in the ECHA registration dossier (0.43–10 mg L^−1^; ECHA, 2018), extended by one lower step (20 µL L^−1^, 0.2 mg L^−1^).

A stock solution was prepared immediately before use by mixing 1 mL e-liquid with 99 mL M4 medium (1% v/v, i.e., 10,000 µL L^−1^, corresponding to 100 mg L^−1^ nominal nicotine) for 10 min at 500 rpm. Aliquots of 0.2, 0.43, 0.94, 2.1, 4.5 and 10 mL of the stock solution were pipetted directly into the individual test vessels and made up to 100 mL with M4 medium (20–1,000 µL L^−1^). The control received medium only. No nicotine-only, nicotine-free or carrier (propylene glycol/glycerol) controls were included.

### 2.3 Test design and conditions

The test was based on OECD Test Guideline 202 (OECD, 2004) with modifications. Each of the six concentrations and the control comprised three replicates (A–C) of five neonates, i.e., 15 animals per concentration, in 100 mL glass laboratory bottles (Schott) with 100 mL test medium (static, no renewal). The vessels were coded K (control) and 1–6 (20, 43, 94, 210, 450 and 1,000 µL L^−1^) with the replicates A–C (e.g., 6C is the third replicate at 1,000 µL L^−1^). The positions of the vessels were randomized. The test was started on 1 December 2026 at 09:45, and the animals were examined after 24, 48 and 72 h, always at 09:45; the 72-h reading extends the 48 h of the guideline. The animals were not fed up to the 72-h reading (OECD, 2004); a further reading after 6 d and the feeding are described in Section 2.6. The photoperiod was 16:8 h light:dark at 5,000 lx, and the incubation temperature was 21 ± 1 °C, checked regularly in the control vessels.

Water chemistry was measured in additional test vessels without animals (control and highest concentration): pH (WTW pH 340i), dissolved oxygen (WTW Oxi 330i), and conductivity and temperature (WTW Cond 315i) of the medium were measured in the control at the start and after 24, 48 and 72 h, and at 1,000 µL L^−1^ after 48 and 72 h. No measurements were made in the vessels containing animals during the first 72 h. Further measurements after 6 d are described in Section 2.6.

### 2.4 Observations and endpoints

Each animal was assigned to one of four mutually exclusive states: dead (no movement of any kind within 15 s after gentle agitation of the vessel; OECD, 2004), immobile (alive, but no longer able to swim in a directed manner, for example because of adhering material), impaired (able to swim in a directed manner, but more slowly because of sticky attachments) or free (no attachments and unimpaired swimming speed). Per vessel, the animals alive (free + impaired + immobile), mobile (free + impaired) and free were counted, and the endpoints were calculated cumulatively as the number of animals at the start minus these counts: mortality (dead animals), immobility (dead and immobile animals) and impairment (dead, immobile and impaired animals), so that mortality ≤ immobility ≤ impairment by construction. Impairment is not an endpoint of the guideline, and its scoring is partly subjective. Two observers scored the animals independently at all readings; differences were resolved by consensus.

### 2.5 Sensitivity test with sodium chloride

The sensitivity of the culture was checked with NaCl as reference substance because it is less hazardous than the usual reference substance potassium dichromate and is not carcinogenic. NaCl was dissolved in standard M4 medium at nominal concentrations of 0 (control), 1, 2, 4, 6 and 8 g L^−1^. Test vessels, volume, number of animals per vessel (three replicates of five neonates), age and origin of the animals, light, temperature and scoring were the same as in the main test (Sections 2.1–2.4). The test was started on 25 November 2026 at 12:30 and read after 24 and 48 h for immobility (including dead animals) and mortality. pH, oxygen, temperature and conductivity were measured (meters as in Section 2.3) in a vessel with medium but without animals at the start and after 48 h, and after 48 h in one control vessel and one vessel at 8 g L^−1^.

### 2.6 Spot-check observations: microscopy, video, 6-d reading, recovery and feeding

In addition to the endpoints, we made spot-check observations on single animals or on the vessels. These were not primary aims of the study, were not planned as replicated experiments and are descriptive.

Animals selected at random from vessel 6C (1,000 µL L^−1^) were photographed after 72 h with a Leica light microscope and a Leica DFC7000 T camera (1920 × 1440 pixels) in dark-field illumination, using 5× and 10× objectives (total magnification 50× and 100×). The images were not edited, except for the addition of scale bars. The scale was taken from the calibration stored in the image files (0.91 µm per pixel at 5× and 0.45 µm per pixel at 10×), which corresponds to the pixel size of the camera (4.54 µm) divided by the objective magnification. Animals selected at random from the control (vessel K-C) were examined in the same way; no control image is shown.

About 72 h after the start, one animal from the control (vessel K-C) and one animal from the highest concentration (1,000 µL L^−1^, vessel 6C) were selected at random and each placed in a drop of M4 medium in a well with an outer diameter of 0.5 cm. After an acclimatization of 1 min, each animal was recorded from above with a Leica Wild M10 stereomicroscope and an ODC854 camera at 30 frames per second (1920 × 1080 pixels; recordings were longer than 120 s).

The first 120 s (3,600 frames) of each recording were analyzed with a Python 3.13 script (pandas, McKinney, 2010; OpenCV, Bradski, 2000; NumPy, Harris et al., 2020; SciPy, Virtanen et al., 2020) that was written with the support of an AI system (Claude Sonnet 5.5; Anthropic, 2026). Following the usual steps of video tracking software (Rodriguez et al., 2018; Kim et al., 2023), the animal was detected by background subtraction (median of 120 frames; threshold of 28 gray levels of 255; largest object ≥ 2,500 pixels), and its centroid was tracked. The scale was derived from the outer rim of the well (5.0 mm), which was detected with the Hough transform (Duda & Hart, 1972). The total distance moved, the percentage of time moving (speed > 0.5 mm s^−1^) and the mean speed during movement were calculated (cf. Bownik, 2017). The tracks were checked on video overlays, and the dependence on the settings was tested. Because one animal per group was recorded, the indicators are descriptive and were not tested statistically.

The observation was continued as a spot check until 7 December 2026, nominally 6 d after the start. After the 72-h reading, all vessels, including the recovery vessel and the two additional vessels without animals (control and 1,000 µL L^−1^), were fed with 1 mL of a suspension of the green alga *Desmodesmus subspicatus* from our culture (Section 2.1) in High-Hardness (HH) medium (Baer & Goulden, 1998; DIN EN ISO 8692, 2012) that contained less than 0.1 mg carbon per mL, to see whether food intake reveals further toxic effects.

At 6 d, the animals alive, mobile and free were counted per vessel as described in Section 2.4. Vessels K-C and 6C were not counted because animals had been taken from them for microscopy and the video recordings. pH, dissolved oxygen, conductivity and temperature were measured again in the control and at 1,000 µL L^−1^ (in the additional vessels without animals, as at 72 h) and, in addition, in control vessel B (with animals and algae) and in vessel 6A (1,000 µL L^−1^; with algae, all animals dead).

For the recovery attempt, vessel 5C (450 µL L^−1^) was selected at random, and all five animals from this vessel were pipetted at the 72-h time point into a new vessel with fresh M4 medium without e-liquid to see whether the immobility can be reversed. The animals were evaluated after 6 d together with the other vessels. The 6-d observations and the recovery attempt are reported only as further observations (Section 3.4).

### 2.7 Data analysis

For each time point and endpoint, the numbers of affected animals per vessel (of five) were related to the logarithm of the nominal concentration (control excluded) by a binomial logistic regression (McCullagh & Nelder, 1989). The EC_50_ and its 95% confidence interval were derived from the fitted curve by the delta method (Ritz et al., 2015), with a quasi-binomial correction in case of overdispersion (Pearson φ > 1). If no concentration reached 50% effect, the EC_50_ is given as larger than the highest concentration; if the effect jumped between neighboring concentrations, so that no regression was possible (complete separation), the interval between the highest concentration with < 50% effect and the lowest with ≥ 50% effect is reported. Analyses were run in R 4.4.2 (R Core Team, 2024), and figures were drawn with ggplot2 4.0.2 (Wickham, 2016). The R script was developed with the help of an AI system (see Declarations).

## 3 Results

### 3.1 Sensitivity test with NaCl

No control animal was immobile or dead (Table 1). The 48-h immobility EC_50_ was 4.59 g L^−1^ NaCl (95% CI 4.13–5.10; Table 2, Figure 1), and all animals at 8 g L^−1^ were dead after 24 h. The wide interval of the 24-h mortality estimate (Table 2) results from a single dead animal at 4 g L^−1^ and strong overdispersion between the replicates. Water chemistry is given in Table 3.

**Table 1.** Sensitivity test with NaCl: raw data. Number of animals (of five) in each of the three replicate vessels (A/B/C).

| **NaCl (g L<sup>-1</sup>)** | **Alive 24 h** | **Mobile 24 h** | **Alive 48 h** | **Mobile 48 h** |
|---|---|---|---|---|
| 0 (control) | 5/5/5 | 5/5/5 | 5/5/5 | 5/5/5 |
| 1 | 5/5/5 | 5/5/5 | 5/5/5 | 5/5/5 |
| 2 | 5/5/5 | 5/5/5 | 5/5/5 | 5/5/5 |
| 4 | 5/5/4 | 5/5/4 | 5/5/4 | 4/4/4 |
| 6 | 5/5/5 | 2/1/2 | 1/2/2 | 0/1/0 |
| 8 | 0/0/0 | 0/0/0 | 0/0/0 | 0/0/0 |

Five neonates per vessel; standard M4 medium.

**Table 2.** Sensitivity test with NaCl: EC_50_ and LC_50_ (g L^−1^ NaCl, nominal) with 95% confidence intervals.

| **Endpoint** | **24 h** | **48 h** |
|---|---|---|
| Immobility (including dead animals) | 5.46 (4.92–6.07) | 4.59 (4.13–5.10) |
| Mortality | 6.78 (4.53–10.14)† | 5.46 (4.92–6.07) |

† Strongly overdispersed (Pearson φ = 21.4); the confidence interval is widened accordingly (Section 2.7).

**Table 3.**
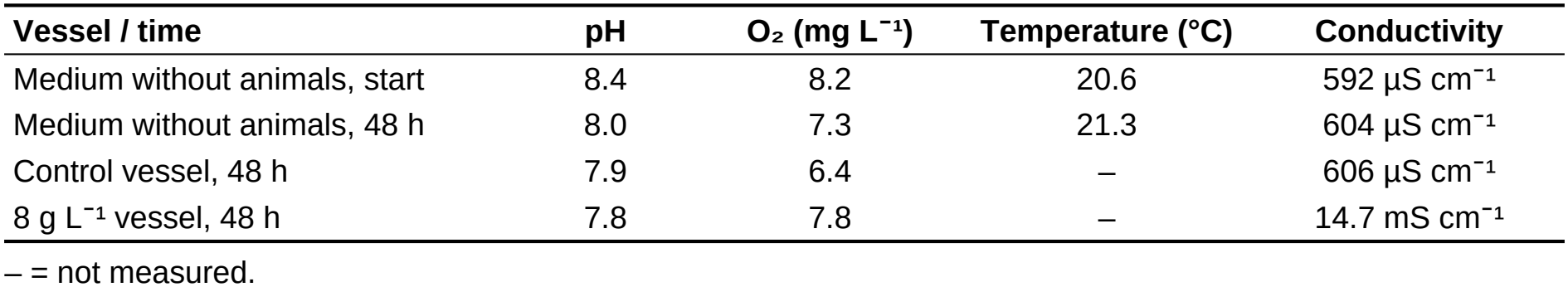
Sensitivity test with NaCl: water chemistry.

**Figure 1.**
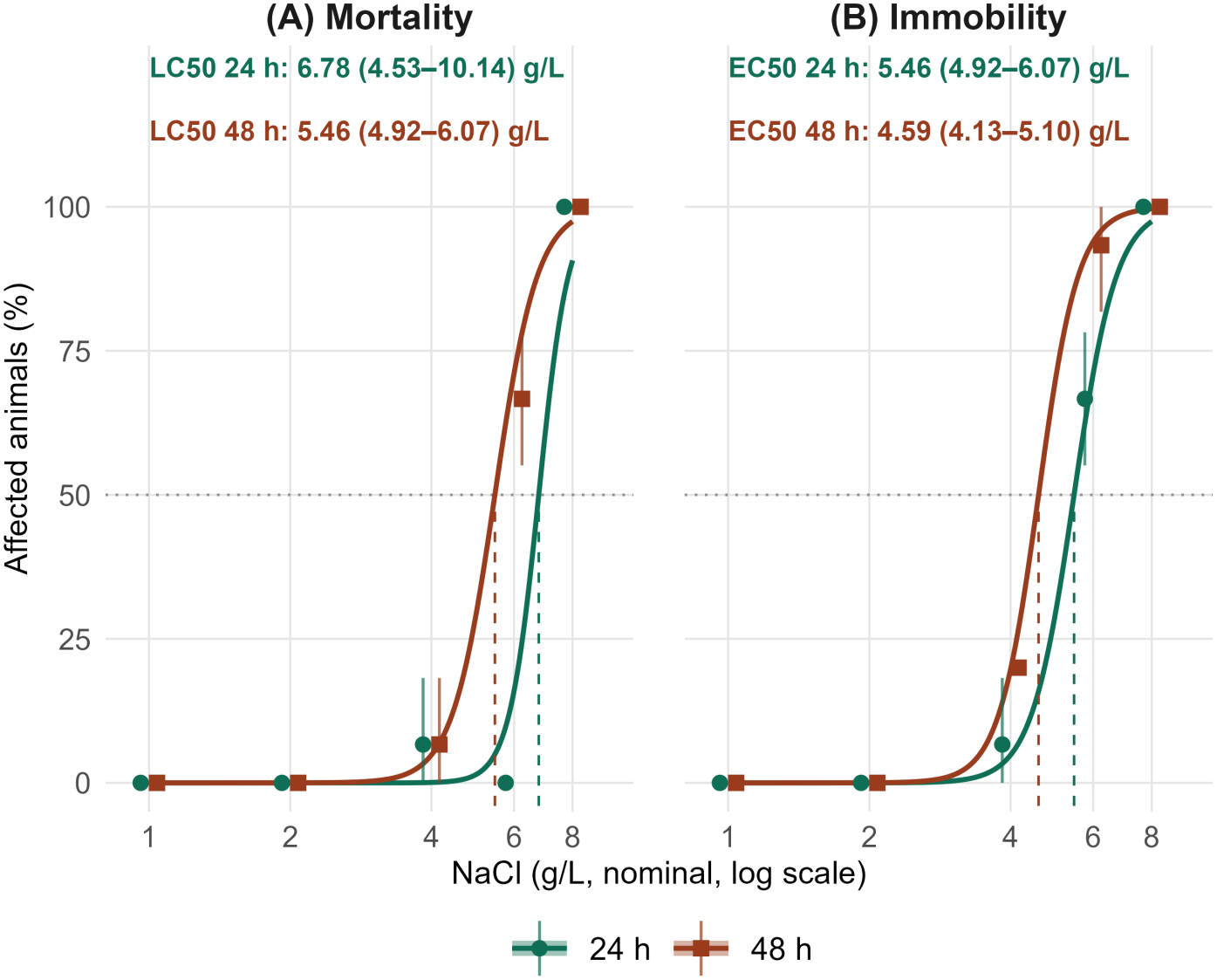
Sensitivity test with NaCl: concentration–effect curves for (A) mortality and (B) immobility (including dead animals) of *D. magna* after 24 h and 48 h. Points, mean ± SD of three replicates; lines, binomial logit regression; EC_50_ with 95% confidence interval.

The 48-h immobility EC_50_ (4.59 g L^−1^) and the 48-h LC_50_ (5.46 g L^−1^) are in the range of published acute NaCl values for *D. magna*, which include an EC_50_ of 5.9 g L^−1^ (Gonçalves et al., 2007) and a 48-h LC_50_ of 5.48 g L^−1^ (Martínez-Jerónimo & Martínez-Jerónimo, 2007).

### 3.2 Control performance and test conditions of the e-liquid test

No control animal was dead, immobile or impaired after 24, 48 or 72 h (0/15 each), which meets the validity criterion of the guideline of no more than 10% immobilized animals in the control (OECD, 2004). Water chemistry was measured in additional vessels without animals (Section 2.3; Table 4). Dissolved oxygen in the control decreased from 7.8 mg L^−1^ at the start to 6.4 mg L^−1^ after 24 h and 5.8 mg L^−1^ after 48 h and was 7.8 mg L^−1^ after 72 h; at 1,000 µL L^−1^, it was 5.8 mg L^−1^ after 48 h and 7.4 mg L^−1^ after 72 h. It thus remained well above the minimum of 3 mg L^−1^ required at the end of the test (OECD, 2004) in these vessels; oxygen consumption by the animals was not measured, and no measurements were made at the other concentrations (Section 4.6). The control pH decreased from 8.2 at the start to 8.0 after 24 h and 7.9 after 48 h and was 7.9 after 72 h; at 1,000 µL L^−1^, it was 7.8 after 48 h and 7.8 after 72 h. The control conductivity was 596, 606, 602 and 619 µS cm^−1^ at the start and after 24, 48 and 72 h; at 1,000 µL L^−1^ (611 and 619 µS cm^−1^ after 48 and 72 h), it was close to the control. The temperature of the medium was 21.0– 21.6 °C.

**Table 4.** Water chemistry of the e-liquid test, measured in additional vessels without animals: control and 1,000 µL L^−1^ e-liquid (10 mg L^−1^ nicotine equivalent). Mean ± SD of the single readings at the measurement times.

| **Parameter** | **Control, 0–72 h (n = 4)** | **Control, 48–72 h (n = 2)** | **1,000 µL L<sup>-1</sup>, 48–72 h (n = 2)** |
|---|---|---|---|
| pH | 8.0 ± 0.1 | 7.9 ± 0.0 | 7.8 ± 0.0 |
| O<sub>2</sub> (mg L<sup>-1</sup>) | 7.0 ± 1.0 | 6.8 ± 1.4 | 6.6 ± 1.1 |
| Conductivity (µS cm<sup>-1</sup>) | 605.8 ± 9.7 | 610.5 ± 12.0 | 615.0 ± 5.7 |
| Temperature (°C) | 21.2 ± 0.2 | 21.3 ± 0.1 | 21.4 ± 0.3 |

Mean ± SD (sample SD) of single readings at different times (control: 0, 24, 48 and 72 h, except temperature: 24, 48 and 72 h, n = 3; 1,000 µL L^−1^: 48 and 72 h), not of replicates; with n = 2, the SD serves for orientation only. All values come from additional test vessels without animals; no water chemistry was measured in vessels with animals during the first 72 h. The single readings are given in Section 3.2.

### 3.3 Mortality, immobility and impairment

#### Mortality

No animal died within 48 h at any concentration up to 1,000 µL L^−1^. After 72 h, 4 of the 90 exposed animals were dead (3/15 at 94 µL L^−1^ and 1/15 at 1,000 µL L^−1^), none at the other concentrations and none in the control. This distribution is not related to concentration, so that the LC_50_ is larger than 1,000 µL L^−1^ (10 mg L^−1^ nicotine equivalent) and could not be determined (Table 5, Figure 2; raw data in Table 6).

**Table 5.**
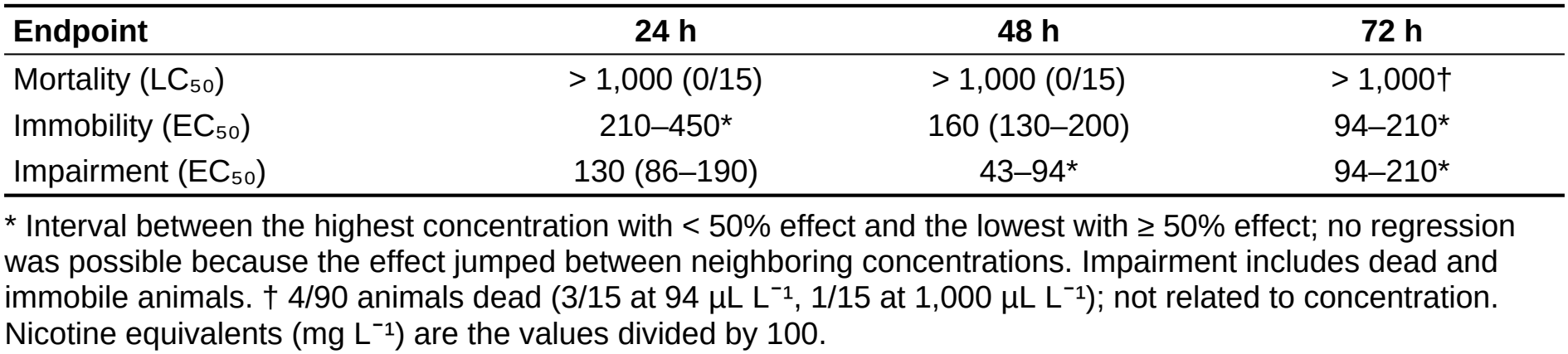
E-liquid test: LC_50_ and EC_50_ (µL e-liquid per liter, nominal) with 95% confidence intervals.

| **Endpoint** | **24 h** | **48 h** | **72 h** |
|---|---|---|---|
| Mortality (LC<sub>50</sub>) | > 1,000 (0/15) | > 1,000 (0/15) | > 1,000† |
| Immobility (EC<sub>50</sub>) | 210–450* | 160 (130–200) | 94–210* |
| Impairment (EC<sub>50</sub>) | 130 (86–190) | 43–94* | 94–210* |

\* Interval between the highest concentration with < 50% effect and the lowest with ≥ 50% effect; no regression was possible because the effect jumped between neighboring concentrations. Impairment includes dead and immobile animals. † 4/90 animals dead (3/15 at 94 µL L<sup>-1</sup>, 1/15 at 1,000 µL L<sup>-1</sup>); not related to concentration. Nicotine equivalents (mg L<sup>-1</sup>) are the values divided by 100.

**Table 6.** E-liquid test: raw data. Number of animals (of five) in each of the three replicate vessels (A/B/C).

| **E-liquid, µL L<sup>-1</sup> (nicotine, mg L<sup>-1</sup>)** | **Alive 24/48 h** | **Alive 72 h** | **Mobile 24 h** | **Mobile 48 h** | **Mobile 72 h** | **Free 24 h** | **Free 48 h** | **Free 72 h** |
|---|---|---|---|---|---|---|---|---|
| 0 (control) | 5/5/5 | 5/5/5 | 5/5/5 | 5/5/5 | 5/5/5 | 5/5/5 | 5/5/5 | 5/5/5 |
| 20 (0.2) | 5/5/5 | 5/5/5 | 5/5/5 | 5/5/5 | 5/5/5 | 5/5/5 | 5/5/5 | 5/5/5 |
| 43 (0.43) | 5/5/5 | 5/5/5 | 5/5/5 | 5/5/5 | 5/5/5 | 5/5/5 | 5/5/5 | 5/5/5 |
| 94 (0.94) | 5/5/5 | 3/4/5 | 5/5/5 | 4/5/5 | 3/3/4 | 0/5/3 | 0/1/0 | 3/3/4 |
| 210 (2.1) | 5/5/5 | 5/5/5 | 5/5/5 | 3/0/0 | 0/0/0 | 1/0/4 | 0/0/0 | 0/0/0 |
| 450 (4.5) | 5/5/5 | 5/5/5 | 0/0/0 | 0/0/0 | 0/0/0 | 0/0/0 | 0/0/0 | 0/0/0 |
| 1,000 (10) | 5/5/5 | 5/4/5 | 0/0/0 | 0/0/0 | 0/0/0 | 0/0/0 | 0/0/0 | 0/0/0 |

Free = alive and mobile, without attachments and with unimpaired swimming speed (Section 2.4). Nominal e-liquid concentrations (nicotine equivalent in parentheses).

**Figure 2.**
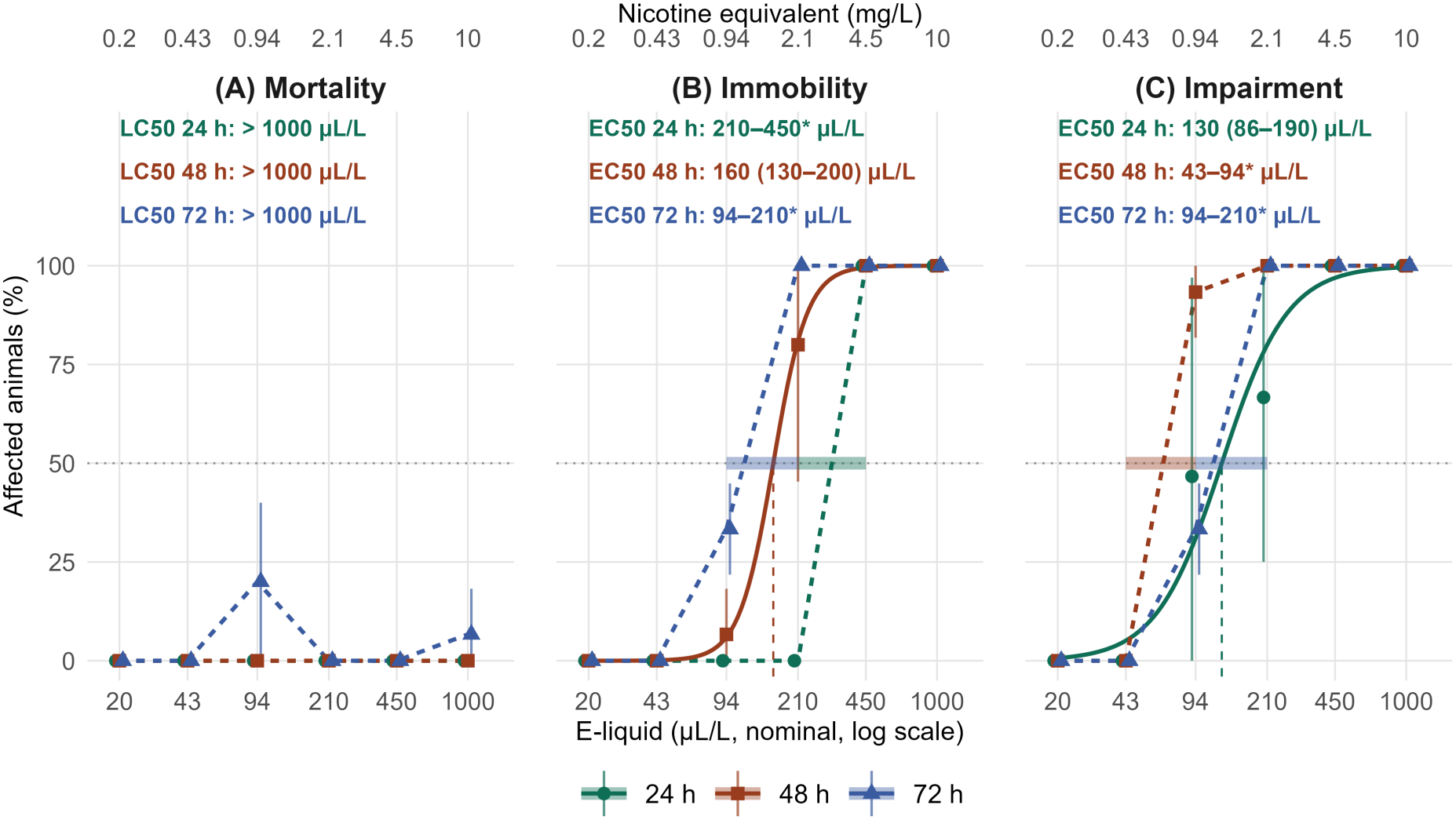
Concentration–effect curves of the e-liquid test for (A) mortality, (B) immobility and (C) impairment of *D. magna* after 24, 48 and 72 h. Points, mean ± SD of three replicates; solid lines, binomial logit regression; dashed lines, connected means where no regression was possible; * interval (see Table 5). Concentrations are nominal e-liquid volumes per liter (lower axis); the upper axis gives the nicotine equivalent (mg L^−1^).

#### Immobility

(including dead animals). After 24 h, no animal was immobile up to 210 µL L^−1^, whereas all animals at ≥ 450 µL L^−1^ were; because of this jump, no regression was possible, and the EC_50_ lies between 210 and 450 µL L^−1^. After 48 h, immobility rose steeply from 1/15 animals at 94 µL L^−1^ to 12/15 at 210 µL L^−1^, with an EC_50_ of 160 µL L^−1^ (95% CI 130–200; 1.6 mg L^−1^ nicotine equivalent). The immobile animals at ≥ 450 µL L^−1^ were still alive at 24 and 48 h. After 72 h, all animals at ≥ 210 µL L^−1^ were immobile or dead (44 of these 45 animals were alive), and none of the immobile animals had regained mobility; the EC_50_ lay between 94 and 210 µL L^−1^ (Table 5).

#### Impairment

(animals not free, including dead and immobile animals). After 24 h, the EC_50_ was 130 µL L^−1^ (95% CI 86–190; 1.3 mg L^−1^ nicotine equivalent), with 7/15 animals not free at 94 µL L^−1^ and 10/15 at 210 µL L^−1^. After 48 h, 14/15 animals at 94 µL L^−1^ were not free, whereas all animals at ≤ 43 µL L^−1^ were free, so that the EC_50_ lies between 43 and 94 µL L^−1^, one concentration step below immobility (Table 5). Animals that were not free but still swam were less severely affected than immobile animals: they swam more slowly because of adhering material. In the light-microscope images of animals from the highest concentration (vessel 6C; animals selected at random), whitish, flocculent material adhered to the carapace, the tail spine and the appendages, and round droplets or bubbles were visible in and on the carapace (Figure 3); neither was seen in control animals (vessel K-C). After 72 h, 10/15 animals at 94 µL L^−1^ were free again (1/15 after 48 h), so that the EC_50_ (94–210 µL L^−1^) was higher than at 48 h (Table 5); we assume that this release results from molting, which was not recorded (Section 4.3). At ≥ 210 µL L^−1^, no animal was free.

**Figure 3.**
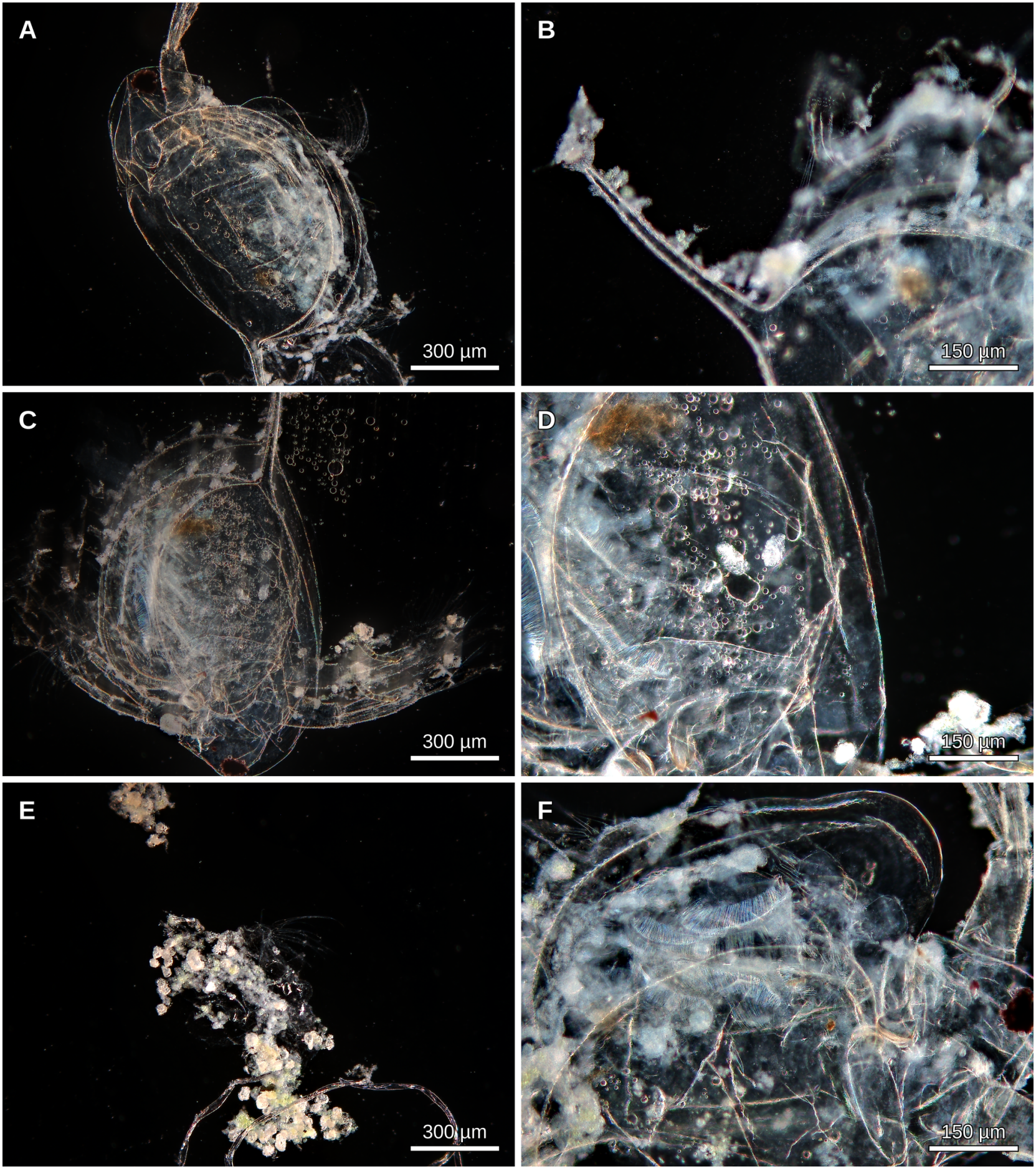
Light-microscope images (dark field) of *D. magna* neonates from vessel 6C (1,000 µL L^−1^ e-liquid; animals selected at random) after 72 h. Left column, 5× objective (A, C, E; scale bars 300 µm); right column, 10× objective (B, D, F; scale bars 150 µm). (A, C) Whole animals with whitish material adhering to the carapace and its margins. (B) Tail spine and carapace margin with adhering particles. (D) Carapace with adhering white particles and round droplets or bubbles. (E) Aggregate of whitish to yellowish particles next to an exuvia (thin, transparent structure at the lower edge). (F) Appendages and carapace of an animal with adhering material. The images are spot checks of single animals; no control image is shown.

### 3.4 Spot-check observations

#### Swimming behavior in the video recordings

As a spot check, one animal per group was recorded. In the 120 s analyzed, the control animal swam continuously along irregular paths across the whole well, whereas the animal from 1,000 µL L^−1^ moved slowly and circled along the wall of the well, in about five loops in the same direction (Figure 4A, B). The animal at 1,000 µL L^−1^ covered 48.0 mm, about one third of the distance of the control animal (146.6 mm; Table 7). Its mean speed during movement and the time moving were also lower. The antennae of the animal at 1,000 µL L^−1^ were beating, so it was alive and not completely paralyzed. The percentage of time moving depended strongly on the speed threshold (0.25 to 1.0 mm s^−1^), the distance moved less on the sampling interval (0.1 to 1 s); we therefore regard the distance moved as the more robust indicator. The small well limits the distance that can be covered; the values are therefore comparable only between the two recordings.

**Table 7.** Swimming indicators of one control animal (vessel K-C) and one animal at 1,000 µL L^−1^ e-liquid (vessel 6C) in the first 120 s of a video recording from above (descriptive).

| **Indicator** | **Control animal** | **Animal at 1,000 µL L<sup>-1</sup>** |
|---|---|---|
| Total distance moved (mm) | 146.6 | 48.0 |
| Time moving (% of 120 s) | 65.0 | 30.1 |
| Mean speed during movement (mm s<sup>-1</sup>) | 1.61 | 0.62 |

Movement threshold 0.5 mm s<sup>-1</sup> (speed over 0.5 s); distance calculated from positions at 0.2-s intervals.

**Figure 4.**
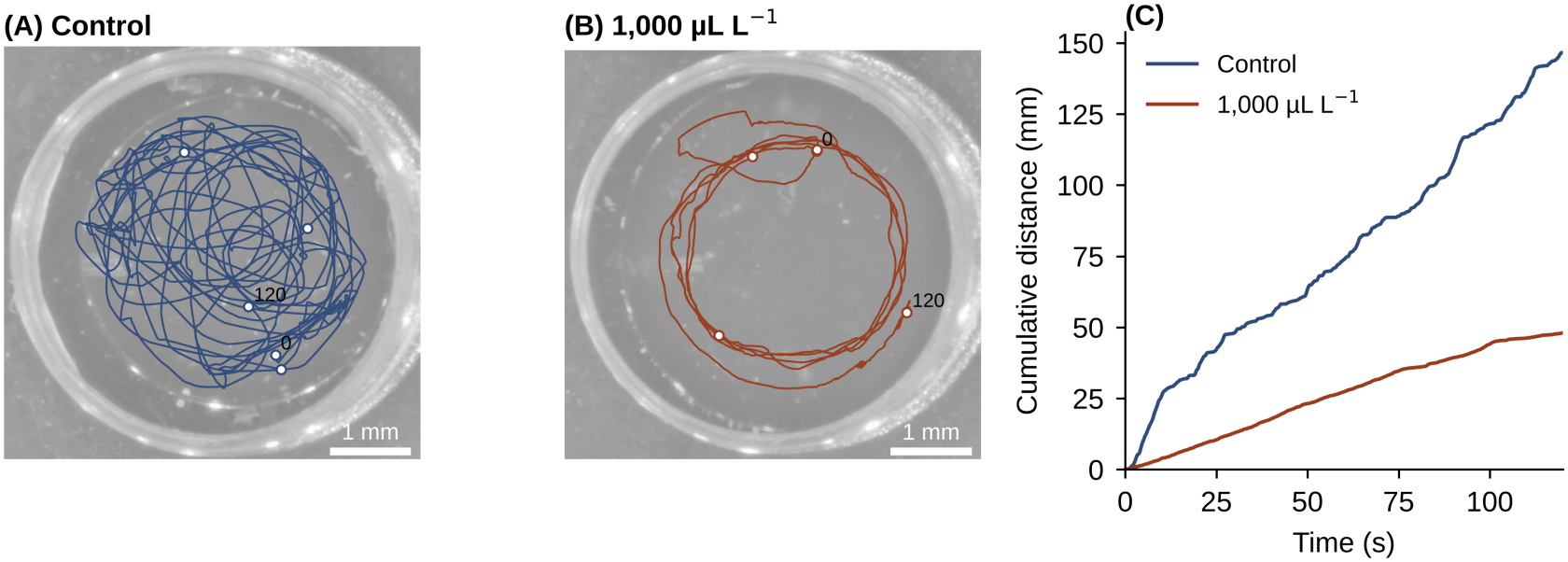
Swimming paths of (A) one control animal (vessel K-C) and (B) one animal at 1,000 µL L^−1^ e-liquid (vessel 6C; 10 mg L^−1^ nicotine equivalent), both selected at random, in a well during the first 120 s of the video recordings, with the positions at 0, 30, 60, 90 and 120 s marked, and (C) the cumulative distance moved. Scale bars, 1 mm (outer diameter of the well taken as 5.0 mm).

#### Observations after 6 d

All animals in the control (10/10 in vessels K-A and K-B) and at 20 µL L^−1^ (15/15) were alive, mobile and free of attachments (Table 8). The same applied to the animals at 43 µL L^−1^ (15/15), but more than half of the animals in all three vessels at this concentration showed nervous, circling and apparently hyperactive swimming; this behavior was not quantified and not scored as impairment. At 94 µL L^−1^, only 2 of 15 animals were still alive (one each in vessels 3B and 3C), and both were immobile; none of the animals was mobile or free, whereas 10/15 had been free after 72 h (Table 6). In all vessels evaluated at ≥ 210 µL L^−1^ (4A–C, 5A, 5B, 6A, 6B), all 35 animals were dead, although 34 of them had been alive after 72 h. The five animals from vessel 5C, which had been transferred at the 72-h time point into a new vessel with fresh medium (recovery attempt), were dead as well. Between 43 and 94 µL L^−1^, mortality after 6 d thus rose from 0/15 to 13/15; because of this jump, no regression was possible, and the interval is 43–94 µL L^−1^ (0.43–0.94 mg L^−1^ nicotine equivalent).

**Table 8.** Spot check after 6 d: raw data. Number of animals (of five) in each of the three replicate vessels (A/B/C).

| **E-liquid, µL L<sup>-1</sup> (nicotine, mg L<sup>-1</sup>)** | **Alive 6 d** | **Mobile 6 d** | **Free 6 d** |
|---|---|---|---|
| 0 (control) | 5/5/n.d. | 5/5/n.d. | 5/5/n.d. |
| 20 (0.2) | 5/5/5 | 5/5/5 | 5/5/5 |
| 43 (0.43) | 5/5/5 | 5/5/5 | 5/5/5 |
| 94 (0.94) | 0/1/1 | 0/0/0 | 0/0/0 |
| 210 (2.1) | 0/0/0 | 0/0/0 | 0/0/0 |
| 450 (4.5) | 0/0/0† | 0/0/0† | 0/0/0† |
| 1,000 (10) | 0/0/n.d. | 0/0/n.d. | 0/0/n.d. |

Reading on 7 December 2026 (6 d after the start). Free = alive and mobile, without attachments and with unimpaired swimming speed (Section 2.4). n.d. = not determined: animals had been taken from replicate C of the control (K-C) and of 1,000 µL L<sup>-1</sup> (6C) for microscopy and the video recordings. † Replicate C of 450 µL L<sup>-1</sup> (5C): the five animals had been transferred at the 72-h time point into a new vessel with fresh M4 medium without e-liquid (recovery attempt); all were dead after 6 d. At 43 µL L<sup>-1</sup>, more than half of the animals in all three vessels showed nervous, circling and apparently hyperactive swimming (not scored).

#### Water chemistry after 6 d

In the additional vessels without animals (algae added after 72 h), the pH at 1,000 µL L^−1^ was lower than in the control after 6 d (7.7 vs. 8.7, i.e., by about 1 unit), whereas it had been close to the control after 48 and 72 h (7.8 vs. 7.9; Table 4). The same difference was seen in the vessels with animals: the pH was 7.9 in vessel 6A (1,000 µL L^−1^; algae added, all animals dead) and 8.9 in control vessel B (animals and algae; Table 9). Oxygen was lower at 1,000 µL L^−1^ (4.8 mg L^−1^) than in the control (6.6 mg L^−1^), and in vessel 6A (5.4 mg L^−1^) than in control vessel B (6.8 mg L^−1^); conductivity was slightly higher (650 vs. 634 µS cm^−1^ and 644 vs. 641 µS cm^−1^, respectively). All pH values stayed within the range of 6–9 recommended for the test medium, and all oxygen concentrations remained above 3 mg L^−1^ (OECD, 2004). The pH was not measured at 1,000 µL L^−1^ at the start and after 24 h.

**Table 9.** Water chemistry after 72 h and 6 d in the control, at 1,000 µL L^−1^ e-liquid (10 mg L^−1^ nicotine equivalent) and in two further vessels.

| **Parameter** | **Control, 72 h** | **Control, 6 d** | **1,000 µL L<sup>-1</sup>, 72 h** | **1,000 µL L<sup>-1</sup>, 6 d** | **Control B, 6 d** | **Vessel 6A, 6 d** |
|---|---|---|---|---|---|---|
| pH | 7.9 | 8.7 | 7.8 | 7.7 | 8.9 | 7.9 |
| O<sub>2</sub> (mg L<sup>-1</sup>) | 7.8 | 6.6 | 7.4 | 4.8 | 6.8 | 5.4 |
| Conductivity (µS cm<sup>-1</sup>) | 619 | 634 | 619 | 650 | 641 | 644 |
| Temperature (°C) | 21.2 | 20.9 | 21.2 | 20.8 | 20.5 | 20.5 |

Control and 1,000 µL L<sup>-1</sup>: additional vessels without animals (algae added after the 72-h reading); the 72-h values are those of Table 4. Control B = control vessel B (with animals and algae); vessel 6A = 1,000 µL L<sup>-1</sup> with algae (all animals dead). Values are single readings, rounded to one decimal (conductivity: integers).

#### Recovery and feeding

The recovery attempt was not successful: all five animals from vessel 5C (450 µL L^−1^; selected at random), which had been transferred at the 72-h time point into a new vessel with fresh M4 medium without e-liquid, were dead after 6 d in this recovery vessel. The animals at ≥ 94 µL L^−1^ died although algae had been added to all vessels, including the recovery vessel, after the 72-h reading (Section 2.6); whether the animals ingested the algae was not checked.

## 4 Discussion

### 4.1 Main findings

In this exploratory test, the e-liquid caused no mortality within 48 h at nominal concentrations of up to 1,000 µL L^−1^ (10 mg L^−1^ nicotine equivalent). After 72 h, 4 of 90 exposed animals were dead, without relation to concentration (none at 210 and 450 µL L^−1^), so that an LC_50_ could not be measured. The animals were nevertheless strongly affected. The concentration–effect relationship for immobility was steep: after 48 h, immobility rose from 1/15 animals at 94 µL L^−1^ to 12/15 at 210 µL L^−1^ and 15/15 at 450 µL L^−1^. Evaluated by mortality within 72 h, the e-liquid would have appeared non-toxic up to 1,000 µL L^−1^, whereas the EC_50_ of immobility was 160 µL L^−1^ (0.16 mL L^−1^). The immobile animals were not dying within 72 h (44 of 45 animals at ≥ 210 µL L^−1^ were alive, but none had regained mobility), but the spot check after 6 d showed that they died later: all animals in the evaluated vessels at ≥ 210 µL L^−1^ and 13 of 15 animals at 94 µL L^−1^ were dead, whereas all animals at ≤ 43 µL L^−1^ were alive (Section 3.4). The immobility at ≥ 210 µL L^−1^ thus preceded death, and the short-term mortality reading underestimated the lethal effect of the e-liquid.

Expressed as nicotine equivalents, the EC_50_ values of the mobility-related endpoints lie below the 48-h EC_50_ of nicotine in the ECHA registration dossier (3 mg L^−1^; 95% CI 1.68– 5.36; ECHA, 2018), which corresponds to 300 µL L^−1^ of our e-liquid. Our 48-h immobility EC_50_ (160 µL L^−1^; 1.6 mg L^−1^ nicotine equivalent) is about half of that value, and the confidence intervals overlap only marginally. The 24-h impairment EC_50_ (130 µL L^−1^; 1.3 mg L^−1^) and the 48-h impairment interval (43–94 µL L^−1^; 0.43–0.94 mg L^−1^) lie at or below the lower limit of the dossier’s confidence interval (168 µL L^−1^; 1.68 mg L^−1^). At 210 µL L^−1^ (2.1 mg L^−1^, the NOEC of the dossier), 10/15 animals were impaired already after 24 h, 12/15 were immobile after 48 h and 15/15 after 72 h. Because our concentrations are nominal concentrations of a mixture, these lower effect concentrations suggest that constituents other than nicotine, or physical effects of the liquid, contribute to the effect. The test designs differed: the dossier study was semi-static (medium renewed after 24 h), run in the dark at about 20 °C with 4 × 5 neonates per concentration in 60 mL and (S)-nicotine as test item, whereas ours was static, at 16:8 h light:dark and 21 °C, with 3 × 5 neonates in 100 mL and a nicotine-salt e-liquid. In the dossier, none of 20 animals was immobile at 2.1 mg L^−1^ after 24 or 48 h, and all were immobile at 4.5 mg L^−1^, so its EC_50_ is an interpolation between two tested concentrations; at the same nominal concentration (2.1 mg L^−1^), 12 of 15 animals were immobile after 48 h in our test.

Three explanations are possible, and our design cannot separate them. First, nicotine, an agonist of nicotinic acetylcholine receptors, may act neurotoxically. Second, other constituents, including flavorings, may be toxic alone or in combination with nicotine. Third, oily or viscous constituents may impair animals physically, for example by adhesion, as described for other materials (Dabrunz et al., 2011; Blewett et al., 2018). Distinguishing between them requires a nicotine-only control, a nicotine-free e-liquid of the same flavor and a carrier control, ideally with measured concentrations. Figure 3 shows material adhering to animals at 1,000 µL L^−1^, but its composition was not analyzed.

The carriers propylene glycol and glycerol are unlikely to account for the effects. A compilation of acute toxicity data lists a 48-h EC_50_ of propylene glycol for *D. magna* above 10 g L^−1^ (Kühn et al., 1989, as cited in Ohio Environmental Protection Agency, 2006), and the 48-h LC_50_ of pure propylene glycol for *Ceriodaphnia dubia* was 18.34 g L^−1^ (Pillard, 1995). Glycerol had a 48-h LC_50_ above 1% (about 10 g L^−1^) in *D. magna*; in the sublethal tests at 0.5%, heart rate and the movement of claws and appendages did not change significantly, and swimming speed changed by less than 5% after 48 h (Olaru et al., 2025). With the PG:VG ratio of 50:50 assumed in Section 2.2, the carriers would be present at about 0.5 g L^−1^ (propylene glycol) and 0.6 g L^−1^ (glycerol) at the highest concentration of our test and at about 0.08 and 0.09 g L^−1^ at the 48-h immobility EC_50_ (160 µL L^−1^). These amounts are at least about 17 times (highest concentration) and more than 100 times (EC_50_) lower than the acute effect concentrations reported in the literature (EC_50_ or LC_50_ above 10 g L^−1^). This argument depends on the composition estimated from retailer information, and it does not exclude interactions of the carriers with other constituents, for example as a vehicle for lipophilic flavorings. Consistent with this, formulated propylene glycol deicers containing additives were about 18 times more toxic to *C. dubia* than pure propylene glycol (48-h LC_50_ 1.02 vs. 18.34 g L^−1^), and other compounds in glycol mixtures may contribute substantially to the toxicity (Pillard, 1995).

### 4.2 The impairment endpoint

Impairment appeared at lower concentrations than immobility, one concentration step lower after 48 h, and may therefore add information when immobility alone is scored. It is not an endpoint of the guideline, and it includes immobile and dead animals by construction. Animals with adhering material that still swam, although more slowly, were scored as mobile and would count as unaffected in the standard evaluation, although they were clearly impaired. A comparable physical impairment at concentrations below the lethal concentration has been described for animals immobilized at the water surface (Blewett et al., 2018). Unlike immobility, impairment was partly reversible: at 94 µL L^−1^, 10/15 animals were free after 72 h, compared with 1/15 after 48 h (Section 4.3). In the spot-check video recordings (one animal per group), the animal at 1,000 µL L^−1^ covered about one third of the distance of the control animal (48 vs. 147 mm in 120 s) and circled slowly along the wall of the well, which is consistent with a real loss of directed mobility; this rests on one animal per group. The animal recorded had been scored as immobile in its test vessel but moved slowly after the transfer into clean medium. Whether this movement along the wall was active swimming or passive could not be decided from the recording. The scoring is partly subjective, although two observers scored the animals independently and resolved differences by consensus (Section 2.4), and the replicates differed substantially: after 24 h at 94 µL L^−1^, 5, 0 and 2 of five animals were impaired, which widens the confidence interval of the 24-h EC_50_. Whether this reflects true variation between vessels or scoring noise cannot be decided from the present data. Quantification of swimming from video recordings would make the endpoint more robust.

### 4.3 Reversibility of the impairment and a possible role of molting

Between 48 and 72 h, the number of unimpaired (free) animals at 94 µL L^−1^ rose from 1/15 to 10/15 (Table 6). The number of mobile animals did not rise, because three animals had died; the increase therefore reflects animals that had carried adhering material, swam slowly and now swam freely again. We assume that this release results from molting: lipophilic constituents of the e-liquid adhere to the carapace and are shed together with the exuvia, so that the molted animal is freed from the material that held it. This is an assumption: molting was not recorded, exuviae were not counted, and the lipophilic constituents of the e-liquid are unknown. A coating of the body surface can interfere with molting in *D. magna* (Dabrunz et al., 2011). Where more material adheres, molting may be hindered, which could explain why no animal at ≥ 210 µL L^−1^ regained mobility within 72 h (not tested).

Whether molting could account for the release depends on the molting interval. At 20 °C, juvenile *D. magna* molt about every 36 h (Duneau & Ebert, 2012), and neonates shed their first carapace within 24 h after release from the brood chamber, although the timing of the first molts varies with age (Traudt et al., 2017). Animals that were not older than 24 h at the start should therefore have molted once or twice within 72 h. Molting is thus plausible, but a release only between 48 and 72 h would require that the material adhered again after an earlier molt or that molting was delayed, for example because the animals were not fed (Duneau & Ebert, 2012); molting was not recorded, so that the data cannot decide between these possibilities. The shed exuviae carry the adhering material and often form aggregates with the animals, in which the animals remain immobile (our observation, not quantified; Figure 3E shows an aggregate of particles next to an exuvia). Molting would then free an animal from its own coating but may create a new source of entrapment. Failed molting or entrapment could also be related to the three animals that died at 94 µL L^−1^, but the small numbers and the lack of information on the cause of death do not allow this conclusion. Even if molting frees animals from the adhering material, the release was not lasting: after 6 d, no animal at 94 µL L^−1^ was free, and 13 of 15 were dead (Sections 3.4 and 4.4).

### 4.4 Delayed mortality, apparent hyperactivity and the failed recovery

The 6-d spot check changes the picture of the e-liquid from immobilizing but not lethal to immobilizing and delayed lethal. At ≥ 94 µL L^−1^, almost all counted animals were dead on day 6, although only 4 of 90 animals had died up to 72 h, without relation to concentration. Two explanations are in line with our observations. First, the adhering material (Figure 3) may have prevented food uptake, so that the animals starved: they were not fed up to the 72-h reading, animals that are immobile or slowed by attachments can hardly reach and filter food, and neonates may have only small energy reserves. Second, nicotine or another constituent may act with a delay, so that an effect on the nervous system became lethal only after days of exposure. For neonicotinoids, which act on the same type of receptor as nicotine, lethal effects at low exposure concentrations can take days to appear, and acute tests may therefore underestimate their toxicity (Sánchez-Bayo & Tennekes, 2020); whether this applies to nicotine or to an e-liquid in *D. magna* is not known. Both explanations predict that late mortality increases with concentration, as observed. Adding algae after 72 h does not separate them, because animals hindered by adhering material may not have been able to ingest the algae, and we did not check the gut content. The control animals, kept in the same unrenewed medium, were alive after 6 d (Table 8), so that the medium and the duration alone did not cause the deaths. A contribution of deteriorating water quality in the unrenewed vessels, for example through microbial degradation of the carriers and decaying animals, cannot be excluded: after 6 d, the pH at 1,000 µL L^−1^ was about 1 unit lower than in the control (7.7 vs. 8.7; vessel 6A 7.9 vs. control vessel B 8.9) and oxygen was lower (4.8 vs. 6.6 mg L^−1^; Table 9), although all pH values stayed within the range of 6–9 recommended for the test medium and oxygen remained above 3 mg L^−1^ (OECD, 2004). After 48 and 72 h, the pH at 1,000 µL L^−1^ (7.8) had been close to that of the control (7.9), so that an acidifying effect of the e-liquid was not evident during the first 72 h; why the pH was lower after 6 d is not known. The algae added after 72 h (Section 2.6) may have contributed to the pH and oxygen changes, because photosynthesis raises both, but whether algal growth differed between the vessels was not examined. The 6-d mortality interval of 43– 94 µL L^−1^ (0.43–0.94 mg L^−1^ nicotine equivalent) lies below the 48-h NOEC of the ECHA dossier (2.1 mg L^−1^; ECHA, 2018), but the exposure durations differ, and the values cannot be compared directly.

More than half of the animals in all three vessels at 43 µL L^−1^ showed nervous, circling and apparently hyperactive swimming at 6 d. Hyperactivity is the kind of response expected from an agonist of nicotinic acetylcholine receptors, which keeps the receptors activated and causes continuous excitation of nerves and muscles, with convulsions and trembling before paralysis, as described for neonicotinoids in insects (Sánchez-Bayo & Tennekes, 2020). The observation may therefore point to an effect of nicotine on the nervous system rather than to a purely physical effect of adhering material, which slowed the animals at higher concentrations. It is not specific, however: other constituents of the e-liquid, or stress, for example from hunger, could also change swimming behavior. The behavior was not quantified, was not part of our scoring scheme and was noted only at the 6-d reading, so that we do not know when it began. In other small crustaceans, particle exposure caused hypoactivity as well as hyperactivity, depending on particle type, size and temperature (Biefel et al., 2024a, 2024b). The circling along the wall seen in the video recording of the animal at 1,000 µL L^−1^ (Section 3.4) resembles it in kind, but this animal moved slowly (Table 7). If confirmed, hyperactivity would be the effect at the lowest concentration in this study (43 µL L^−1^; 0.43 mg L^−1^ nicotine equivalent), below the lowest concentration with immobility or impairment in the first 72 h (94 µL L^−1^).

In the recovery attempt, all five animals that were transferred from 450 µL L^−1^ into fresh medium without e-liquid were dead after 6 d, like the animals that had remained in the exposure vessels. Two explanations, which are not exclusive, are possible. The droplets and the adhering material may have remained on the animals after the transfer, because a change of medium does not remove them and molting, which could shed them, may be hindered by the coating (Section 4.3). Alternatively, nicotine may already have acted, with an effect that develops later and is no longer prevented by removing the animals from the exposure.

### 4.5 Relevance for e-cigarette waste

Product law limits the content of a legal disposable e-cigarette to 2 mL at no more than 20 mg mL^−1^ nicotine, i.e., 40 mg nicotine (§ 14 TabakerzG). If these 2 mL of e-liquid were released completely into water and diluted, the nominal concentration of our 48-h immobility EC_50_ (160 µL L^−1^) would be reached in about 12.5 L and the upper end of the 48-h impairment interval, which is also the lowest concentration with delayed mortality after 6 d (94 µL L^−1^), in about 21 L. If nicotine were responsible for the effect, the calculation would have to be based on the nicotine content: a liquid with 20 mg mL^−1^ contains twice as much nicotine per volume as ours, so that the nicotine equivalent of the immobility EC_50_ (1.6 mg L^−1^) would be reached in about 25 L and that of the impairment interval (0.94 mg L^−1^) in about 43 L. This is an illustration with nominal concentrations that ignores mixing, sorption, volatilization and degradation, and it is not a risk assessment. Quantitative data on residual e-liquid in discarded devices would make it more realistic. The illustration indicates, however, that residual liquid should be considered when devices and refill containers are collected and treated, and that a biotest could be a suitable tool for assessing such residues without knowing all constituents, provided this is confirmed with weathered material and leachates, which were not tested here.

### 4.6 Scope and limitations

This exploratory test shows that the e-liquid affects *D. magna*, but not which constituent is responsible. Separating nicotine, flavorings and carrier requires follow-up tests with nicotine-only (salt and free base), nicotine-free and carrier controls and analytically verified concentrations (Section 4.7). These would also replace the nicotine equivalents, which were calculated from the declared content and assume that nicotine benzoate acts like the same amount of free nicotine, and the carrier composition estimated from retailer information. Because the nicotine was present as benzoate salt, whereas the reference values refer to nicotine itself, the comparison with the ECHA data assumes that the salt form does not change the nicotine speciation or toxicity after dilution in buffered M4 medium (pH 7.8–8.2; pKa of nicotine about 8); this was not tested.

With one liquid, one test run and three replicates per concentration, the results are indicative, and a finer concentration series would resolve the steep concentration–effect relationship. The impairment endpoint is not standardized but was scored independently by two observers. The spot-check observations (swimming of one animal per group, 6-d counts after a single algal addition, hyperactivity, recovery attempt) and the water chemistry, measured in additional vessels without animals, are descriptive and provide hypotheses on molting, delayed mortality and hyperactivity for replicated experiments. We tested a fresh, commercially available liquid because it is a defined and reproducible first test item; it does not represent the weathered residues in used or discarded devices, which are exposed to heating, light, volatilization and microbial transformation, so that the scenarios in Section 4.5 illustrate magnitudes and are not exposure estimates. Whether aged liquid or leachates of used devices cause comparable effects remains to be tested. The NaCl result agrees with published values.

### 4.7 Outlook

A repeat test, to be reported separately, should include four replicates per concentration, a finer concentration series around 40–400 µL L^−1^ (0.4–4 mg L^−1^ nicotine equivalent), an observation period of at least 6 d with defined feeding, measured nicotine concentrations at the start and end, and controls with nicotine alone, a nicotine-free e-liquid of the same flavor and the carrier. The gut content of the animals would show whether adhering material prevents feeding, and records of swimming behavior over time would show when hyperactivity begins and whether it depends on concentration. A replicated recovery step, with transfer of immobile animals into clean medium, would show whether the effect is reversible, and counting the exuviae at each reading would show whether molting accounts for the release of impaired animals (Section 4.3).

## 5 Conclusions

In an exploratory acute test, a flavored nicotine-salt e-liquid caused no concentration-dependent mortality in *D. magna* within 72 h at nominal concentrations up to 1,000 µL L^−1^ (10 mg L^−1^ nicotine equivalent; 4 of 90 animals dead, none at 210 and 450 µL L^−1^), so that no LC_50_ could be determined. Nevertheless, the 48-h immobility EC_50_ (160 µL L^−1^; 1.6 mg L^−1^ nicotine equivalent) and the EC_50_ of the additional impairment endpoint lay below the 48-h EC_50_ of nicotine in the ECHA registration dossier (3 mg L^−1^). Immobility at ≥ 210 µL L^−1^ persisted for 72 h without death, whereas the impairment at 94 µL L^−1^ was largely reversible, possibly through molting, which was not recorded. In a spot check after 6 d, however, all animals in the evaluated vessels at ≥ 210 µL L^−1^ and 13 of 15 animals at 94 µL L^−1^ were dead, and more than half of the animals at 43 µL L^−1^ were apparently hyperactive (not quantified), so that in this test, the short-term mortality reading underestimated the effect. The data cannot show whether nicotine, other constituents or physical effects, with starvation as a possible consequence of adhesion, are responsible. They indicate that a mortality reading after 48–72 h may not be adequate for this type of mixture and that a repeat with an observation period of at least 6 d, proper controls and analytics is warranted.

## Declarations

### Data availability

Raw counts per vessel are given in Tables 1, 6 and 8. Further data (R script, tracking data, scripts and analyses of the video, observation sheets, video recordings and photographs) are available from the corresponding author on request.

### Author contributions

Conceptualization, K.H. and F.B.; methodology and planning, F.B. and L.M.; investigation, L.M. and F.B.; data collection and curation, L.M. and F.B.; formal analysis, F.B.; visualization, F.B.; project administration and supervision, F.B.; writing— original draft, F.B.; writing—review and editing, K.H., F.B. and L.M. All authors have read and agreed to this version of the manuscript.

### Use of AI tools

A large language model (Claude Sonnet 5.5; Anthropic, 2026) was used to develop the R analysis script and to run the statistical computations, to write the code for tracking the animals in the video recordings, to prepare figures, and to draft and structure this manuscript. All content was checked by the authors, who take responsibility for it.

